# Distal enhancer perturbation uncovers cross-promoter regulation within the OLIG1/2 regulatory domain

**DOI:** 10.64898/2026.11.30.770311

**Authors:** Giorgia Pozzolini, Noemi Tabanera, Miriam Pagin, Paola Bovolenta, Silvia Nicolis

## Abstract

Regulation of gene transcription is an emerging property of a complex network of three-dimensional interactions involving promoters, enhancers, and regulatory proteins, just beginning to be deciphered. By targeted epigenetic repression (CRISPRoff) in mouse brain-derived neural stem cells, we investigated the role of DNA sequences bearing features of regulatory elements within the chromosome region harbouring the Olig1/2 genes, important for neurodevelopment, and part of the Down Syndrome Critical Region. CRISPRoff-mediated repression of SOX2-bound distal elements, physically connected to both the Olig1/2 promoters, significantly downregulated the connected gene expression. Targeted repression of the Olig1/2 promoters led to their almost complete downmodulation, unexpectedly accompanied by an upregulation of the expression of neighbouring genes Paxbp1 and Synj1, whose promoters are part of the same interaction hub as the Olig1/2 promoters and enhancers in unperturbed cells. In transgenic zebrafish, the Olig1/2-connected DNA region drives GFP expression to the developing telencephalon, eye and neural tube, consistent with the described *Olig2* expression pattern. Our results highlight complex regulatory interactions within the Olig1/2-containing chromosomal domain, that may help the interpretation of human mutations affecting the region, and provide a rationale for future therapeutic hypotheses.

## Introduction

Enhancers regulate gene expression over long genomic distances by contacting target promoters through three-dimensional chromatin interactions (Pollex et al., 2024; Papantonis & Oudelaar, 2025). Although the human genome is fully sequenced, many protein-coding genes remain partially characterized, and much of the non-coding genome remains functionally unresolved. A substantial fraction of neurodevelopmental disease (NDD) risk variants map to non-coding regions, consistent with altered enhancer activity modulating gene expression and lineage behaviour during development (Chen et al., 2023; Shin et al., 2024; Armendariz et al., 2023). Integrative maps combining enhancer-associated histone marks (e.g. H3K27ac, H3K4me1) and chromatin interaction datasets have identified thousands of candidate enhancers contacting active promoters in neural progenitors; many are evolutionarily conserved and overlap disease-linked variation (Barski et al., 2007; Bertolini et al., 2019; D’Aurizio et al., 2022). ChIP–seq datasets reveal SOX2 occupancy at several of these distal elements in neural progenitors, consistent with its central role in neural stem cell (NSC) maintenance and enhancer–promoter connectivity (Bertolini et al., 2019; Peterson et al., 2012; Domingo-Muelas et al., 2023). Although these resources identify potential regulatory elements, functional validation in endogenous chromatin remains essential to determine whether individual sequences measurably contribute to transcription and how multiple elements cooperate within shared regulatory networks.

We used mouse NSCs to functionally interrogate enhancer activity in its native chromatin environment. This reproducible, genetically tractable model enables precise perturbation of regulatory elements and quantitative assessment of transcriptional outcomes. SOX2 molecular functions and enhancer–promoter organization are strongly conserved across mammals, supporting murine NSCs as a model for core regulatory mechanisms governing progenitor identity. Their relative homogeneity also enables high-resolution analysis of enhancer function and regulatory hub architecture, which remains difficult in more complex three-dimensional models.

The *Olig1/Olig2* locus provides a focused setting to address these questions. OLIG1 and OLIG2 are basic helix–loop–helix transcription factors essential for neural lineage decisions. Mouse genetic studies demonstrated that Olig2 is required for motor neuron and oligodendrocyte progenitor specification, whereas Olig1 supports oligodendrocyte differentiation and myelination (Lu et al., 2002; Zhou and Anderson, 2002; Takebayashi et al., 2002). In humans, OLIG2 is expressed in ventral forebrain progenitors and required for interneuron differentiation (Xu et al., 2019; Meijer et al., 2012). *OLIG1/OLIG2* reside on chromosome 21q22, a region implicated in Down syndrome (DS). Studies in trisomic mouse models indicate that increased Olig1/2 copy number alters cortical neurogenesis and interneuron production, whereas partial dosage normalization partially rescues the phenotype (Chakrabarti et al., 2010; Szu et al., 2021; Ishihara et al., 2021). These findings underscore the importance of fine-tuning OLIG gene expression. Consistently, several distal elements contacting the *Olig1/2* locus carry SOX2 ChIP-seq peaks in NSCs, suggesting direct regulatory input from a core determinant of progenitor identity (Bertolini et al., 2019).

Here, we used CRISPR interference (dCas9–KRAB) to repress three conserved distal sequences marked as enhancers that interact with Olig promoters, and quantified transcriptional output by qRT-PCR. We asked whether these elements contribute to *Olig1/2* locus expression and whether perturbing individual nodes within the regulatory hub elicits coordinated effects on nearby genes in the same interaction network.

## Results

### Identification of candidate regulatory elements at the Olig1/2 locus

Candidate regulatory elements were identified based on their overlap with SOX2 ChIP–seq peaks in NCS (Bertolini et al., 2019). To further refine these candidates, we integrated enhancer-associated histone marks (H3K27ac, H3K4me1) with RNA polymerase II–anchored chromatin interaction maps (CHIA-PET) generated in mouse NSC to identify distal elements interacting with Olig promoters (Barski et al., 2007; Bertolini et al., 2019; D’Aurizio et al., 2022). This integrative analysis highlighted three conserved sequences within the Olig regulatory landscape. Two of these elements interacted with the Olig2 promoter, E1 (chr16:91,097,387-91,097,629, mm9) and E3 (chr16:91,174,156-91,174,629, mm9) while a third element (E2; chr16:91,140,665-91,141,037, mm9) interacted with both Olig2 and Olig1, (Fig. 1A; Fig. S1-3). These three regions were selected based on conservation in humans, robust enrichment for H3K27ac and H3K4me1 marks, SOX2 occupancy and concordant support from polymerase-anchored interaction datasets (Barski et al., 2007; Bertolini et al., 2019; D’Aurizio et al., 2022).

**Figure 1.**
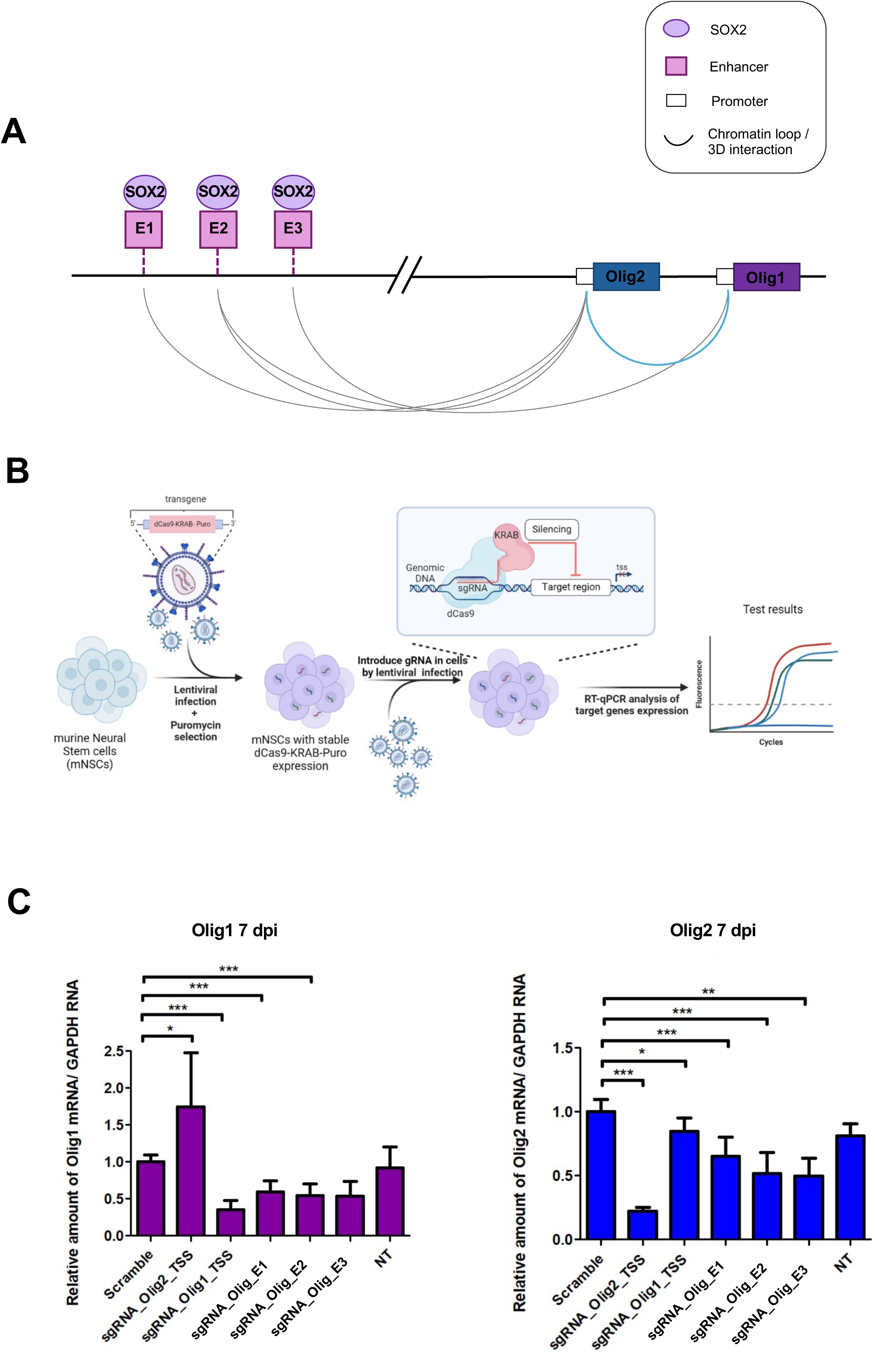
Regulatory landscape of the Olig1/Olig2 locus and CRISPRi-mediated transcriptional repression at 7 dpi. **(A)** Schematic of long-range interactions linking three conserved distal elements (E1–E3; putative enhancers) to the *Olig1*and *Olig2* promoters in mouse neural stem cells. **(B)** Two-step CRISPR interference (CRISPRi) workflow. Cells are transduced with a dCas9–KRAB–puromycin vector and selected, followed by sgRNA transduction targeting anchors or transcription start sites (TSS; positive control), alongside a non-targeting control. RNA is collected for qRT-PCR. **(C)** *Olig1* (left) and *Olig2* (right) mRNA levels at 7 days post-infection, normalised to *GAPDH* and expressed relative to scramble (set to 1). Bars represent mean ± s.d. of three independent experiments. *Olig1*: P = 0.0276 (\**), P < 0.0009 (\*\*\**). *Olig2*: P = 0.0165 (*), P = 0.006 (**), P < 0.0005 (***); paired t-test.

### CRISPRi delivery and assay validation

To investigate the role of candidate regulatory regions in controlling *Olig1/2* transcription, we implemented a two-step lentiviral CRISPR interference (CRISPRi) strategy in mouse NSCs, the context in which *Olig1/2* enhancers were originally identified by CHIA-PET (Bertolini et al., 2019). Neurosphere cultures were first transduced with a dCas9–KRAB-encoding lentivirus and selected with puromycin, then transduced with lentiviral vectors expressing sgRNAs targeting each distal regulatory element. As positive controls, sgRNAs targeting *Olig1* and *Olig2* transcription start sites (TSS) were included to recruit dCas9–KRAB to the promoters and repress transcription. A scrambled sgRNA served as a negative control. All sgRNAs were designed using GT-SCAN to minimize predicted off-target effects. *Olig1* and *Olig2*expression was quantified by qRT–PCR at 72 hours and 7 days post-infection (dpi), normalized to GAPDH and the scramble control. Across biological replicates, TSS-targeting guides consistently produced strong, specific reductions in *Olig1/2* expression, whereas the scrambled sgRNA had no detectable effect, confirming efficient CRISPRi delivery and assay specificity and robustness.

### Temporal dynamics of enhancer perturbation

At 72h, TSS repression already reduced expression of the targeted gene, whereas targeting distal elements produced little change in *Olig* transcripts (Fig. S4), consistent with slower chromatin-mediated effects. By 7 dpi, clear transcriptional changes were observed for all three elements (Fig. 1C). Two elements lowered both *Olig1* and *Olig2* mRNA expression levels, whereas the third selectively reduced *Olig2* expression. This pattern was reproducible across independent experiments, indicating that these distal sequences contribute quantitatively to transcription at this locus. As an internal indicator of regulatory coupling within the locus, direct repression of the *Olig2* promoter (TSS targeting-guides) increased *Olig1* mRNA, suggesting promoter–promoter influence within the domain. Conversely, repression of distal elements interacting with *Olig2* reduced *Olig1*, suggesting that a subset of distal regulatory inputs supports transcription of both promoters. These observations are consistent with models in which promoters within a shared regulatory environment access common enhancer inputs. In such configurations, perturbation of one promoter–enhancer interaction can redistribute regulatory activity among nearby promoters (Furlong and Levine, 2018; Robson et al., 2019; Oudelaar et al., 2019).

### Genes within the Olig regulatory environment respond to *Olig* perturbation

*Paxbp1* and *Synj1* share a regulatory environment with *Olig1* and *Olig2*. To investigate whether *Olig* promoter perturbation influences neighbouring gene transcription, we targeted *Olig1* and *Olig2* TSSs using dCas9-KRAB-mediated CRISPRi and measured *Paxbp1* and *Synj1* expression (Fig. 2A).

**Figure 2.**
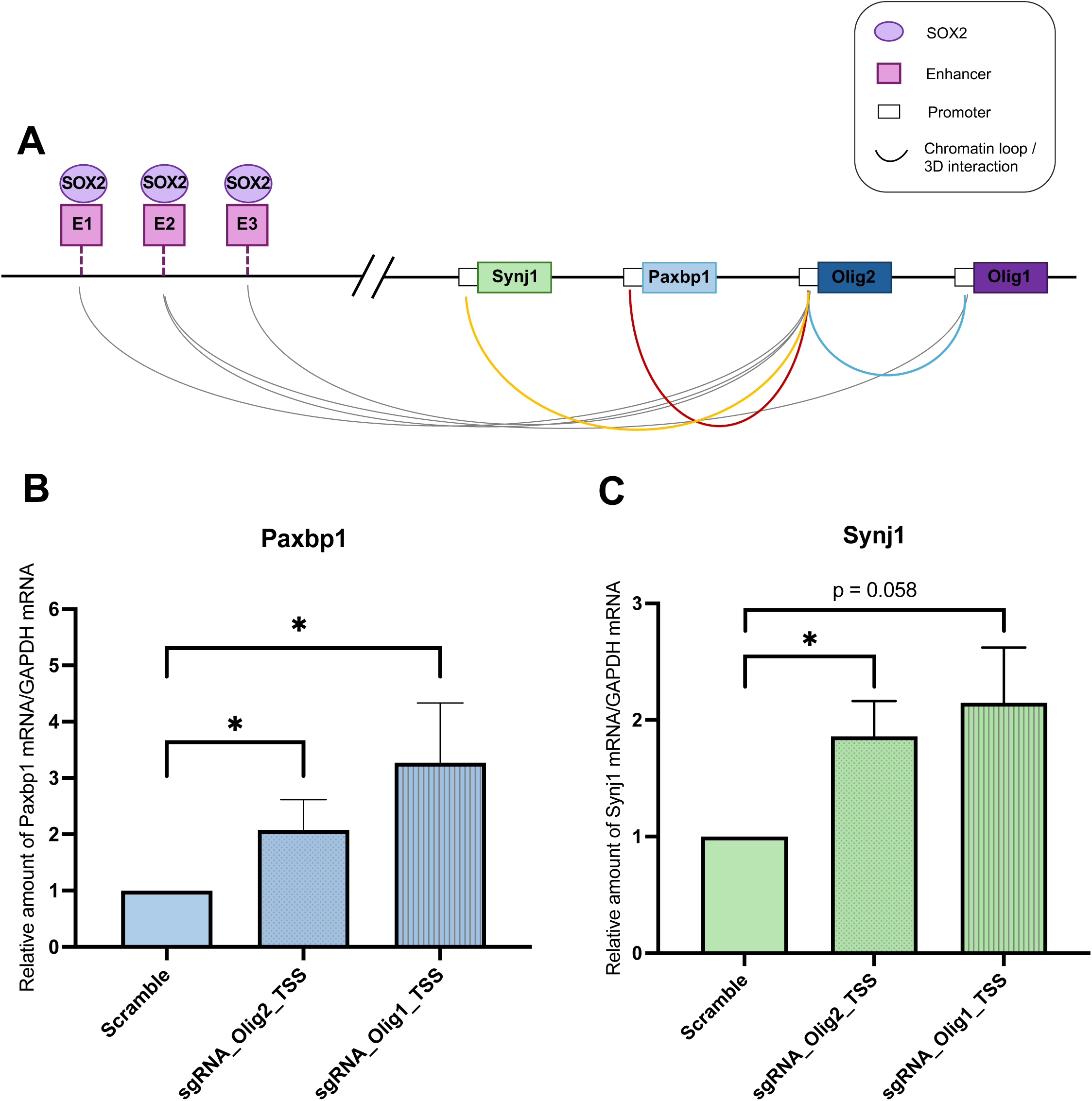
Expression changes at neighbouring genes within the Olig1/Olig2 regulatory environment. **(A)** Schematic of long-range chromatin interactions in mouse neural stem cells, linking three conserved distal elements (E1–E3; putative enhancers) to the *Olig1* and *Olig2* promoters, and showing interactions involving the *Synj1* and *Paxbp1*promoters and promoter–promoter contacts. **(B)** *Paxbp1* mRNA levels in dCas9–KRAB-expressing cells transduced with the indicated sgRNAs, normalised to *GAPDH* and expressed relative to scramble (set to 1). Bars, mean ± s.e.m.; n = 9 independent experiments. P < 0.05 (paired t-test). **(C)** *Synj1* mRNA levels measured as in (B). Bars, mean ± s.e.m.; n = 6 independent experiments. (*) P < 0.05 (paired t-test).

Repression of *Olig1* and *Olig2* promoters was accompanied by significant *Paxbp1* and *Synj1* upregulation (Fig. 2B,C). This reciprocal transcriptional response is consistent with models whereby promoters within a shared three-dimensional regulatory domain compete for, or redistribute access to, common enhancer inputs, such that reduced promoter activity may favour enhancer engagement and transcription at neighbouring promoters (Furlong and Levine, 2018; Oudelaar et al., 2019; D’Aurizio et al., 2022). Although not directly demonstrating promoter competition or enhancer redistribution, these experiments suggest that *Olig* promoter perturbation can influence transcriptional output within the local regulatory environment.

### Zebrafish enhancer assay reveals conserved activity of the Olig E2 element

To assess *in vivo* regulatory activity of candidate enhancers, we cloned the *Olig* E2 sequence into the zebrafish enhancer-detection (ZED) vector upstream of a minimal promoter driving GFP expression and performed transient reporter assays. The vector also contains a cardiac actin promoter-driven DsRed reporter, allowing assessment of transgenesis through cardiac muscle fluorescence. We tested the mouse sequence used in CRISPRi experiments and its conserved human ortholog in zebrafish embryos. Both constructs drove reporter expression in head and brain territories (Fig. S5A–D).

The mouse sequence drove eye + brain expression in 49/76 embryos (64.5%) and brain-only expression in 3/76 (3.9%), with limited background (RFP only, 5/76; 6.6%). The human sequence drove less frequent head expression, with eye + brain expression in 9/83 embryos (10.8%), brain-only expression in 22/83 (26.5%) and comparable background (RFP only, 5/83; 6.0%). Extra-head reporter expression (mouse, 19/76; 25.0%; human, 46/83; 55.4%) was consistent with broader enhancer activity in zebrafish or position effects sometimes observed in transient transgenic assays.

Stable F1 and F2 transgenic lines showed consistent expression patterns across generations, supporting reproducible enhancer activity and arguing against transient position effects (Fig. S6; Fig. 3). Strong GFP expression was observed in the telencephalon, dorsal retina and ventral optic nerve head at 24 hpf (Fig. 3A, D). At 48–72 hpf, expression extended to broader regions of the telencephalon, diencephalon and optic fissure (Fig. 3B, C, E, F) and was also detected in ventral neural tube neurons, presumably motor neurons (Fig. 3G, H).

**Figure 3.**
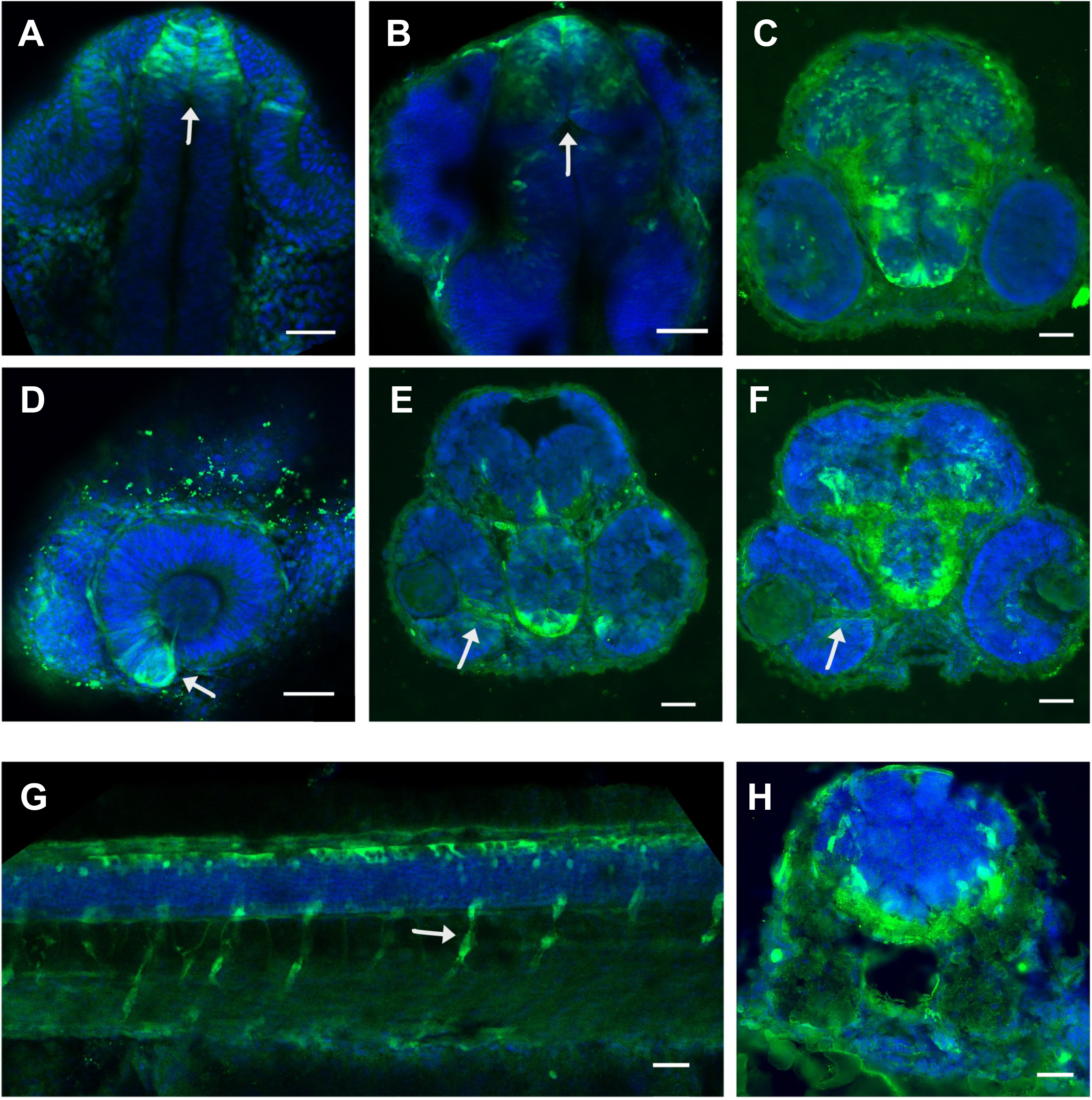
Conserved activity of the Olig E2 element in the zebrafish CNS. Confocal images of F2 transgenic zebrafish embryos expressing GFP under control of the conserved Olig E2 element. Horizontal **(A)** and lateral **(D)** views of 24 hpf embryos show GFP expression in the telencephalon (arrow in A), dorsal optic cup **(A)** and ventral developing optic nerve head **(D)**. Frontal sections of 48 hpf **(B, E)** and 72 hpf **(C, F)** embryos show expression in the telencephalon **(B, C)**, ventral diencephalon and optic fissure **(E, F)**. Lateral **(G)** and transverse **(H)**views of the neural tube at 48 hpf show expression in ventral neurons **(G, H)** and their projections (arrow in G). Scale bar: 50 µm.

Together, these data support conserved, brain-associated *Olig* E2 activity and complement CRISPRi perturbations at the *Olig1/2* locus.

## Discussion

The overlap of responsive elements with SOX2-bound regions suggests SOX2 involvement in enhancer–promoter communication and Olig1/2 regulation (Bonev et al., 2017; Mercurio et al., 2022). OLIG1 and OLIG2 regulate progenitor allocation to motor neuron and oligodendrocyte lineages and remain active in forebrain progenitors (Lu et al., 2002; Zhou and Anderson, 2002; Meijer et al., 2012; Xu et al., 2019). Their location within the Down syndrome critical region highlights the importance of dosage control. OLIG2 overexpression in trisomy-21 models skews interneuron production and contributes to cognitive impairment, whereas partial normalization rescues aspects of the phenotype (Chakrabarti et al., 2010; Ishihara et al., 2021; Szu et al., 2021). SOX2 occupancy also accords with its role in progenitor identity and regulatory competence (Graham et al., 2003; Pevny and Placzek, 2005; Mercurio et al., 2022).

CRISPRi perturbations show that conserved distal elements regulate Olig1/2 transcription. Two enhancers influenced both Olig1 and Olig2 expression, whereas a third preferentially affected Olig2, indicating convergent regulatory inputs with gene-biased effects. Direct repression of the Olig2 promoter increased Olig transcript levels, whereas repression of distal elements connected to Olig2 decreased Olig1, consistent with interdependent promoter outputs. These results suggest shared enhancer resources and redistribution of regulatory activity (Furlong and Levine, 2018; Robson et al., 2019; Oudelaar et al., 2019).

A multi-way enhancer–promoter hub, where promoters simultaneously contact shared enhancers, may explain these contrasting effects (Oudelaar et al., 2019). Repression at the Olig2 TSS may relieve competition and favour Olig1 transcription, whereas repressing distal inputs connected to Olig2 reduces enhancer activity available to Olig1. Similar coupling at developmental loci reflects chromatin architecture and dynamic enhancer allocation (Furlong and Levine, 2018; Robson et al., 2019; Oudelaar et al., 2019).

Paxbp1 and Synj1 upregulation following Olig promoter repression suggests that neighbouring genes may respond to altered promoter activity through shared enhancers. Paxbp1 is a nuclear protein involved in transcriptional regulation through interactions with PAX transcription factors and chromatin-associated complexes, with additional roles in cell-cycle control and cellular fitness (Alharby et al., 2017; Zhou et al., 2021). Its location within the Down syndrome critical region suggests a potential contribution to dosage-sensitive phenotypes associated with altered gene expression in neural progenitors. Synj1 encodes a phosphoinositide phosphatase essential for synaptic vesicle recycling and membrane trafficking, whose dysfunction is linked to neurodevelopmental and neurological disorders, including epilepsy and early-onset neurodegeneration (Scorrano et al., 2024; Al Zaabi et al., 2017; Gao and Nicolson, 2021).

These responses suggest that functionally distinct genes sharing a chromatin domain may compete for and redistribute enhancer activity, potentially amplifying transcriptional effects of local perturbations (Fig. 4).

**Figure 4.**
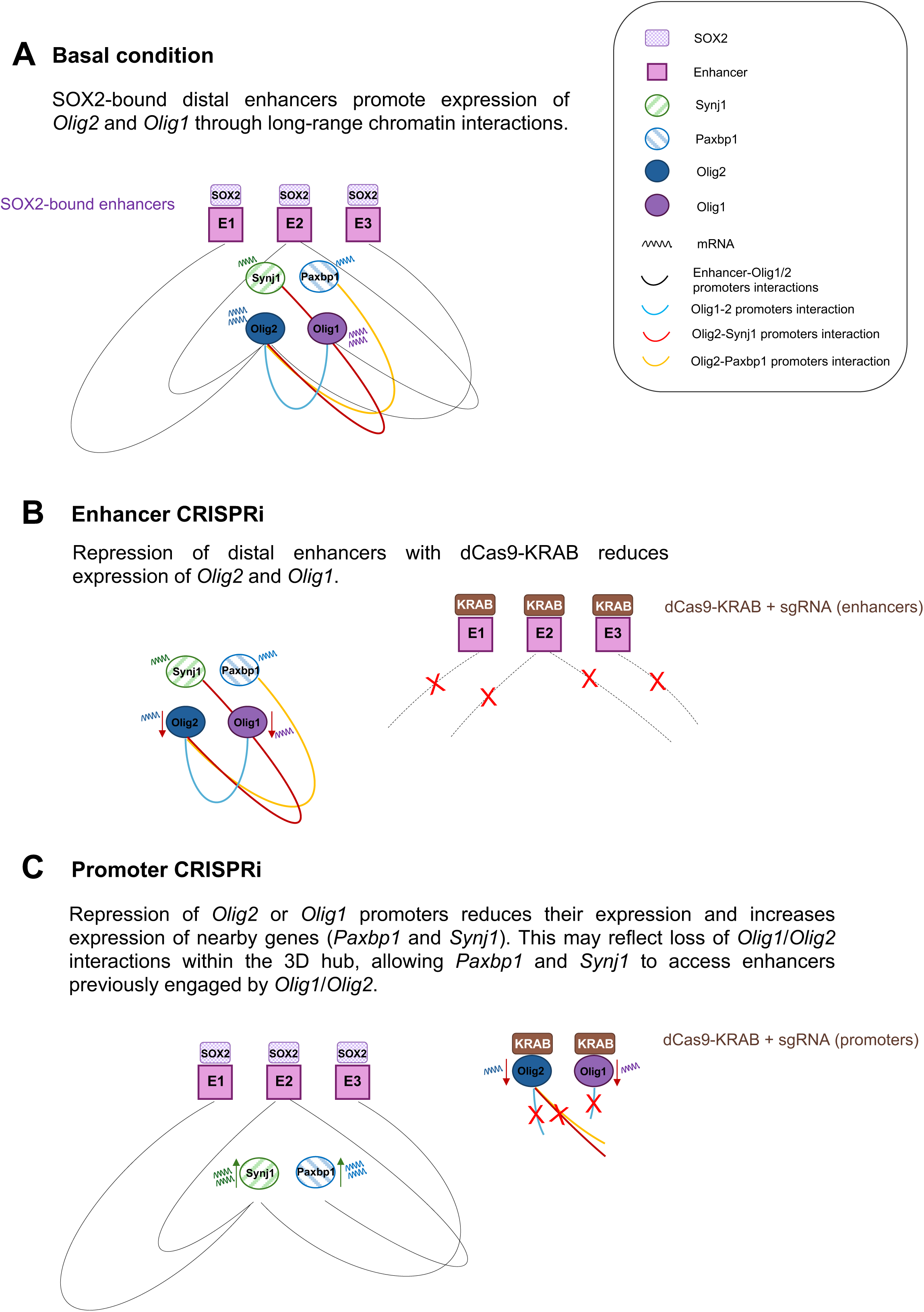
A model suggesting cross-regulation of multiple genes via enhancer-promoter and promoter-promoter interactions in a single chromatin hub (see Fig. 2 for a linear arrangement of the elements shown). **(A)** Under basal conditions, SOX2-bound distal enhancers engage in long-range interactions with the *Olig1* and *Olig2* promoters, supporting transcription within the chromatin environment. The promoters of the adjacent *Paxbp1* and *Synj1* genes also interact with the Olig2 promoter (see Fig. 2), suggesting that they may participate in the same chromatin “hub” in a proportion of the cells. **(B)** CRISPRi-mediated repression of distal enhancers by dCas9–KRAB reduces *Olig1* and/or *Olig2* expression, supporting their contribution to transcriptional regulation (see Fig. 1). Expression of *Paxbp1* and *Synj1* is, comparatively, not as significantly reduced, indicating a relatively minor contribution of the enhancers to their expression at this stage. **(C)** CRISPRi targeting of the promoters of *Olig1* or *Olig2* reduces transcription of the targeted gene while increasing expression of neighbouring *Paxbp1* and *Synj1*. This suggests that promoter perturbation can affect transcription beyond the targeted gene within the local regulatory domain. Chromatin interactions are schematic and not drawn to genomic scale. CRISPRi, CRISPR interference. A note of caution: the chromatin interaction analyses on which the figure is based was obtained by the study of cell populations, but not at the single-cell level, so not all the interactions shown may be present simultaneously in the same cell.

Our zebrafish assay complements these findings. The conserved Olig E2 element drove reporter expression in embryonic head/brain territories, supporting its brain-associated enhancer function and cross-species conservation. Variable reporter expression outside the head is expected in transient assays and likely reflects position effects or broader permissiveness in zebrafish. Nonetheless, the concordance between mammalian CRISPRi and zebrafish reporter activity suggests that Olig E2 contributes to the regulatory environment controlling brain Olig expression (Bessa et al., 2009). F1 and F2 lines confirmed that Olig E2 drives reporter expression in the forebrain, diencephalon and ventral neural tube, consistent with the reported Olig2 expression pattern (Park et al., 2002; Chang et al., 2025).

This pipeline combines enhancer-associated histone marks (H3K27ac and H3K4me1) with polymerase-anchored chromatin interaction maps to prioritise candidate regions and identify bona fide enhancer–promoter pairs (Barski et al., 2007; Javierre et al., 2016). CRISPR interference (CRISPRi) enables scalable, quantitative testing of non-coding elements without altering DNA sequence (Thakore et al., 2015; Fulco et al., 2016; Gasperini et al., 2019), revealing regulatory effects in native chromatin that reporter assays may miss. The slower kinetics following enhancer perturbation compared with promoter targeting are consistent with dCas9–KRAB–mediated repression, which deposits repressive histone marks and requires time to affect transcription. Extending this strategy to human forebrain organoids could enable validation across developmental contexts. Such approaches are increasingly important as non-coding variants emerge as major contributors to neurodevelopmental disease (Maurano et al., 2012; Bertolini et al., 2019; D’Aurizio et al., 2022; Nasser et al., 2021; Satterstrom et al., 2020).

Enhancer perturbation could provide finer control of gene dosage without ablating essential functions. In dosage-sensitive disorders such as trisomy 21, modulating regulatory inputs converging on OLIG genes could help rebalance expression. Enhancer-targeted CRISPRi with lineage-resolved readouts may identify elements whose modulation alters progenitor behaviour (Fulco et al., 2016; Gasperini et al., 2019). As many neurodevelopmental disease variants map to non-coding regions, enhancer–promoter assays could aid interpretation and prioritisation (Nasser et al., 2021; Satterstrom et al., 2020; Furlong and Levine, 2018; Robson et al., 2019; Uyehara & Apostolou, 2023). Although speculative, these approaches could inform dosage-correction strategies for human neurodevelopmental disorders. Notably, enhancer-targeted therapy has shown clinical success in beta-thalassemia and sickle cell disease by inactivating a BCL11A enhancer, thereby increasing fetal hemoglobin expression to compensate for deficient adult hemoglobin (Frangoul et al., 2021). Although its application to neurodevelopmental disorders faces substantial challenges, this approach highlights the therapeutic potential of targeted enhancer modulation in human genetic diseases.

### Limitations and future directions

We tested few distal elements using bulk mRNA measurements; single-cell analyses could reveal progenitor subtype-specific responses. As dCas9–KRAB may cause heterochromatin spreading, alternative repressors or motif-focused base editing could assess specificity (Thakore et al., 2015). Chromatin conformation assays (e.g. Capture-C/HiChIP) could distinguish altered contact probabilities from shared cofactor redistribution underlying Olig1/2 promoter coupling. Testing these elements in human cortical organoids could reveal stage-specific activity and uncoupling of enhancer–promoter proximity and function (Furlong & Levine, 2018; Robson et al., 2019).

Together, enhancer nomination, targeted perturbation and an *in vivo* reporter assay indicate that conserved distal elements sustain Olig1/2 expression and that promoter outputs are interdependent. Shared enhancer inputs, promoter coupling and context dependence inform studies of non-coding regulation in neurodevelopmental genes and prioritisation of elements for mechanistic analysis (Furlong & Levine, 2018; Robson et al., 2019; Oudelaar et al., 2019).

## Supporting information

Pozzolini et al. Supplementary Figures

## Acknowledgements

We thank Leonardo Beccari, Elena Bacchelli, Elvira Zakirova, and members of our laboratories for insightful discussion. This work was supported by grants by Fondazione Telethon-Fondazione Cariplo (GJC21176), the ERA-NET-NEURON Transnational Program (Brain4Sight, NEURON_NDD-255) and the Italian Ministry of University (PRIN-PNRR 2022JKJJ4F) to SKN and the ERA-NET-NEURON corresponding to Spanish MICIN/AEI PCI2022-132938 to PB.

## AI Statement

ChatGPT (OpenAI) was used solely for language editing and stylistic improvements, including English grammar correction, sentence restructuring, and enhancing the clarity and readability of the manuscript; this was always followed by re-reading and verification by the authors. All scientific content, analyses, interpretations, and conclusions were developed and verified by the authors.

## Materials and Methods

### Cell culture

HEK293T (ATCC) were maintained in DMEM High Glucose (10% FBS, 1% L-glutamine, 1% penicillin–streptomycin) at 37 °C, 5% CO_2_ and used at ∼50% confluence for lentivirus production. Mouse neural stem cells (NSCs)cultures were obtained from dissected telencephalon of wild-type and Sox2-deleted P0 mice, and grown in fresh medium (FM): DMEM-F12 with Glutamax (GIBCO), supplemented with 1/50 vol/vol B27 (Life Technologies), 1% of Penicillin-Streptomycin (Euroclone) supplemented with EGF (10 ng/mL, Tebu-bio), and bFGF (10 ng/mL, Tebu-bio) as mitogen, at 37 °C, 5% CO_2_, essentially as described in Bertolini et al., 2019 and Jagga et al., 2021.. All lines were routinely tested mycoplasma-negative.

### sgRNA design and cloning

Single-guide RNAs (sgRNAs) were designed using GT-SCAN to minimize predicted off-target effects within accessible windows at candidate distal elements, and at Olig1/Olig2 transcription start sites (TSS; positive controls). A non-targeting “scramble” sgRNA served as negative control. Oligos were cloned into a U6-sgRNA, EFS-GFP lentiviral backbone by BsmBI ligation; constructs were transformed into *E. coli-*Stbl3 and purified by spin mini/midiprep (Qiagen or equivalent). Guide and primer sequences are provided in Supplementary Table S1.

### dCas9–KRAB vector

CRISPR interference (CRISPRi) used a lentiviral vector expressing dCas9–KRAB linked to a puromycin resistance cassette (dCas9-KRAB–T2A-Puro), enabling antibiotic selection of transduced cells (Thakore et al., 2015).

### Lentivirus production and concentration

HEK293T were co-transfected by calcium phosphate with psPAX2 (Addgene #12260), pMD2.G/VSV-G (Addgene #12259) and the transfer plasmid. For a 150-mm dish: 12 µg psPAX2, 6 µg pMD2.G and a molar-matched amount of transfer plasmid were mixed in 0.1× TE/CaCl_2_, combined 1:1 with 2× HBS to form a precipitate (10–20 min, RT) and added dropwise; medium was replaced after ∼6 h (standard Ca-phosphate protocol). Supernatants were collected at 72 h, cleared (2,000 rpm, 5 min), filtered (0.45 µm PVDF) and concentrated by ultracentrifugation (11,000 rpm, 8 h, 4 °C). Viral pellets were resuspended in PBS, aliquoted and stored at −80 °C. Functional titers were estimated by serial dilution: for dCas9-KRAB–Puro virus, by puromycin-resistant colony-forming units at 72 h; for sgRNA-GFP virus, by GFP positivity at 72 h.

### NSC transduction, selection and CRISPRi perturbations

First, for NSCs transduction, neurospheres were dissociated incubating them in 0.25% trypsin (GIBCO) for 5 minutes at 37°C and, subsequently, ovomucoid (Leibovitz’s L15 medium [GIBCO] containing trypsin inhibitor [Sigma], BSA [Sigma], and 40 μg/mL DNaseI [Sigma] for 5 minutes at 37°C). Spheres were then carefully dissociated mechanically by gently pipetting up and down, centrifuged at 1200 rpm for 4 minutes and cells were resuspended in 1 mL of FM, counted and replated at a density of 5x10^5^ cells/T25cm^2^ flask/5m, in FM with EGF. After 4 hours, cells were transduced with dCas9-KRAB–Puro lentivirus) at a multiplicity of infection (MOI) 30. Cells were incubated overnight at 37°C. Transduced cells were selected in FM with EGF supplemented with puromycin (0,5µg/ml) to stabilize dCas9–KRAB expression. 0,5µg/ml of puromycin was ascertained to be the minimal concentration killing all non-transduced cells, but allowing the growth of vector-transduced cells. Second, dCas9-positive cells were transduced with individual sgRNA-GFP lentiviruses) at a MOI 30. Where required, a brief puromycin “maintenance” pulse was applied to retain the dCas9 population, while sgRNA-positive cells were identified by GFP.

### RNA extraction, reverse transcription and qRT-PCR

Total RNA was extracted using column-based kits, Directzol RNA Miniprep (Zymo Research), treated with DNase (Zymo Research) for 30 minutes at 37° C and 400 ng of RNA were retrotranscribed (High-Capacity cDNA Reverse Transcription Kit, Applied Biosystem). About 5 μL of a 1:25 dilution (adjusted following normalization by GAPDH expression) were used for the real-time PCR. Negative control reactions (without Reverse Transcriptase) gave no PCR amplification. Real-time analysis was performed using StepOnePlus Real-Time PCR System (Applied Biosystems). Specific PCR product accumulation was monitored by using SsoAdvanced Universal SYBR Green Supermix (Bio-Rad) fluorescent dye. Dissociation curves confirmed the homogeneity of PCR products Olig1, Olig2, Paxbp1 and Synj1 were quantified in technical triplicate and normalized to GAPDH using the ΔΔCt method. Primer sequences and cycling conditions are listed in Supplementary Table S2 and S3. TSS-targeting guides gave robust target knock-down; scramble guides had no effect, confirming assay specificity (Thakore et al., 2015).

### Zebrafish enhancer assay (ZED)

A conserved Olig E2 sequence (mouse and human ortholog) was cloned by Gateway LR recombination from pCR™8/GW/TOPO® into the Zebrafish Enhancer Detection (ZED) vector, a Tol2-based system with a *gata2a* minimal promoter driving EGFP and a cmlc2/DsRed transgenesis control, flanked by insulators to reduce position effects (Bessa et al., 2009). DNA was injected into *Danio rerio* embryos at the one-cell stage; embryos were screened for EGFP in head/brain fields at 24–72 hp Embryo numbers, scoring categories and imaging windows are reported in Fig. S5. Procedures complied with institutional and national regulations.

### Rationale and controls for enhancer nomination

Candidate elements were nominated by intersecting enhancer-associated histone marks (H3K27ac/H3K4me1) and SOX2 peaks with polymerase-anchored chromatin-interaction maps in neural progenitors, an approach that enriches for bona fide enhancer–promoter pairs (Fig. S1-3) (Barski et al., 2007; Bertolini et al., 2019). CRISPRi at enhancers typically shows slower kinetics than promoter targeting owing to chromatin-mediated repression by KRAB; this guided sampling at 72 h and 7 days (Thakore et al., 2015). Non-targeting sgRNAs served as negative controls; TSS-targeting sgRNAs as positive controls.

### Statistics

Biological replicate numbers are indicated in figure legends. For qRT-PCR, ΔCt values were analysed by two-tailed Student’s *t*-test unless otherwise stated. Summary plots show mean ± s.e.m.; *P* < 0.05 was considered significant. Proportions in the zebrafish assay are reported as counts/fractions across embryos.

