## Supplementary material for "Distal enhancer perturbation uncovers cross-promoter regulation within the OLIG1/2 regulatory domain": Pozzolini et al. Supplementary Figures

### Supplementary Tables

#### Table S1 – primer oligos for gRNAs

| Primer | Sequence |
| --- | --- |
| Olig1_TSS_gRNA-oligo-fwd | CACCGCACCCCTGGGCGTTAGTGAA |
| Olig1_TSS_gRNA-oligo-rev | AAACTTCACTAACGCCCAGGGGTGC |
| Olig2_TSS_gRNA-oligo-fwd | CACCGCAGCGGAACCCCGAAAGGTG |
| Olig2_TSS_gRNA-oligo-rev | AAACCACCTTTCGGGGTTCCGCTGC |
| E1_gRNA-oligo-fwd | CACCGAGCCGGTTGTTACTATAAAG |
| E1_gRNA-oligo-rev | AAACCTTTATAGTAACAACCGGCTC |
| E2_gRNA-oligo-fwd | CACCGTAATAAGTCCGGAGGGCGAC |
| E2_gRNA-oligo-rev | AAACGTCGCCCTCCGGACTTATTAC |
| E3_gRNA-oligo-fwd | CACCGTTCGGTGTATTTTGGCGTCC |
| E3_gRNA-oligo-rev | AAACGGACGCCAAAATACACCGAAC |
| Scramble1_gRNA-oligo-fwd | CACCGGCTTTCACGGAGGTTCGACG |
| Scramble1_gRNA-oligo-rev | AAACCGTCGAACCTCCGTGAAAGCC |
| Scramble2_gRNA-oligo-fwd | CACCGATGTTGCAGTTCGGCTCGAT |
| Scramble2_gRNA-oligo-rev | AAACATCGAGCCGAACTGCAACATC |

#### Table S2 – primers for qRT-PCR analysis

| Primer | Sequence |
| --- | --- |
| GAPDH, oligo, forward | TGTGTCCGTCGTGGATCTGA |
| GAPDH, oligo, reverse | CCTGCTTCACCACCTTCTTGA |
| Olig1, oligo, forward | GTACTATGCGATTTCCCAGGC |
| Olig1, oligo, reverse | ATGAGGAGATAGGTGGCTGC |
| Olig2, oligo, forward | GTCATCTTCCTCCAGCACCT |
| Olig2, oligo, reverse | GATGTTGAGGTCGTGCATGC |
| Paxbp1, oligo, forward | GACAGCATCAGAAAAGCCCA |
| Paxbp1, oligo, reverse | TCCACATCAGAGCACCCAAT |
| Synj1, oligo, forward | TTGGGTCTAAGGAAGGCGAG |
| Synj1, oligo, reverse | CCACTCTGGCACCTTTGAAC |

**Table S3 - qRT-PCR program on a StepOnePlus (Applied Biosystems)**

| | |
|---|---|
| 95°C | 60’’ |
| 95°C | 15’’ |
| 60°C | 60’’ |
| 95°C | 15’’ |
| 60°C | 60’’ |
| 95°C | 15’’ |

X40 cycles

### Supplementary Figures

#### Figure S1

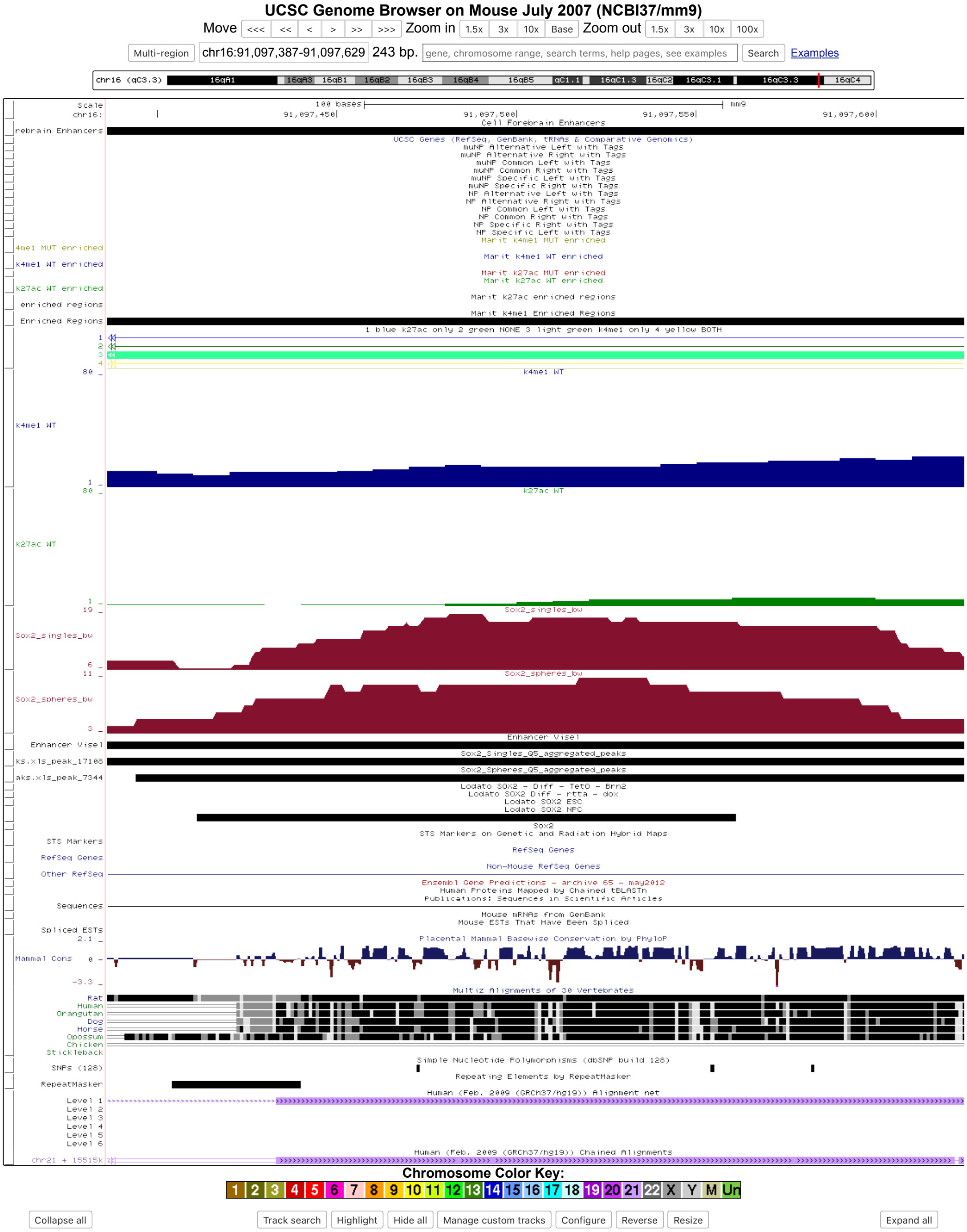

### Figure S2

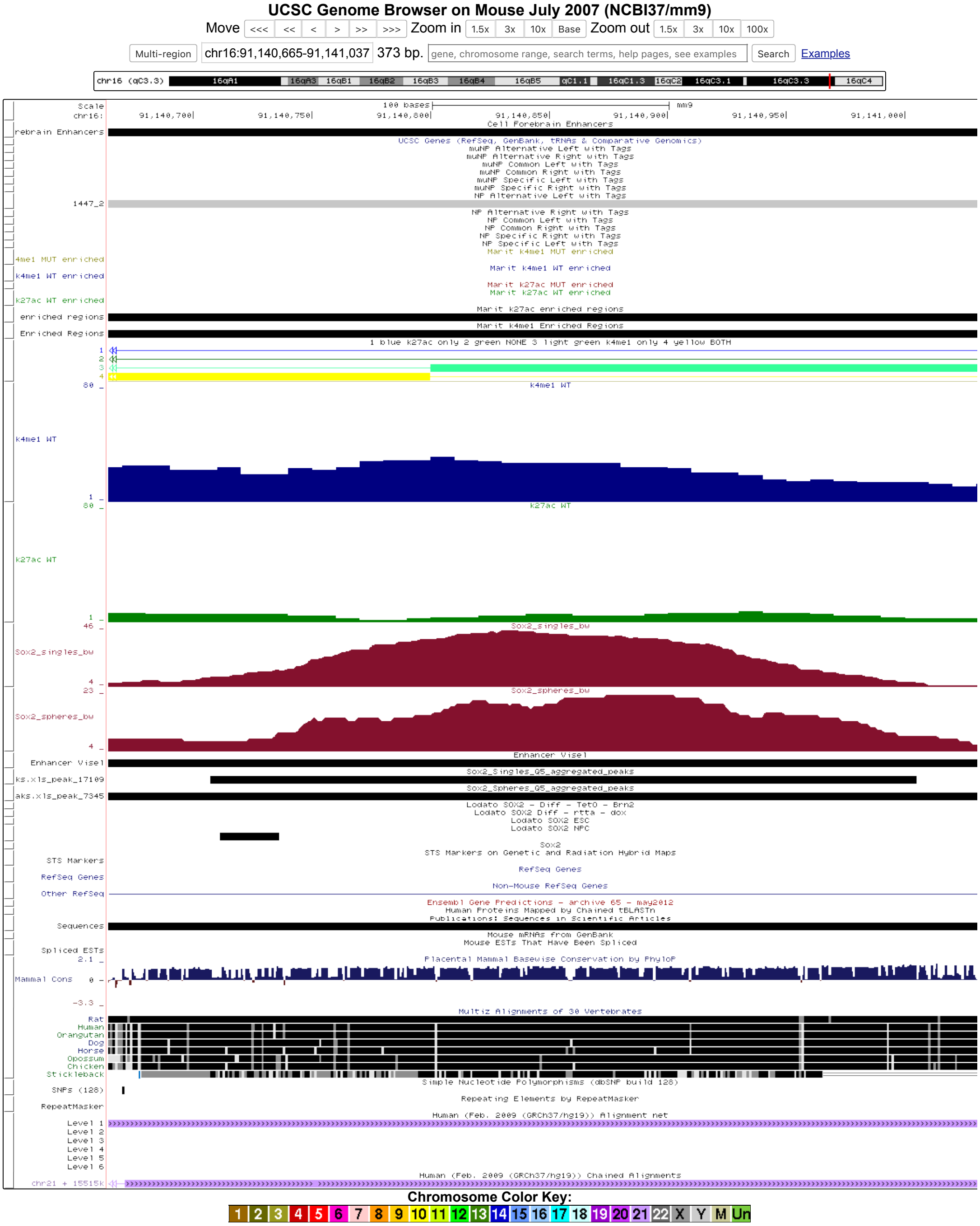

UCSC Genome Browser on Mouse July 2007 (NCBI37/mm9)
Move <<< << < > >> >>> Zoom in 1.5x 3x 10x Base Zoom out 1.5x 3x 10x 100x
Multi-region chr16:91,140,665-91,141,037 373 bp. gene, chromosome range, search terms, help pages, see examples Search Examples
chr16 (qC3.3) 16qA1 16qA3 16qB1 16qB2 16qB3 16qB4 16qB5 qC1.1 16qC1.3 16qC2 16qC3.1 16qC3.3 16qC4
Scale 100 bases mm9
chr16: 91,140,700 91,140,750 91,140,800 91,140,850 91,140,900 91,140,950 91,141,000
Cell Forebrain Enhancers
rebrain Enhancers
UCSC Genes (RefSeq, GenBank, tRNAs & Comparative Genomics)
muNP Alternative Left with Tags
muNP Alternative Right with Tags
muNP Common Left with Tags
muNP Common Right with Tags
muNP Specific Left with Tags
muNP Specific Right with Tags
NP Alternative Left with Tags
1447_2
NP Alternative Right with Tags
NP Common Left with Tags
NP Common Right with Tags
NP Specific Right with Tags
NP Specific Left with Tags
Marit k4me1 MUT enriched
4me1 MUT enriched
Marit k4me1 WT enriched
k4me1 WT enriched
Marit k27ac MUT enriched
Marit k27ac WT enriched
k27ac WT enriched
Marit k27ac enriched regions
enriched regions
Marit k4me1 Enriched Regions
Enriched Regions
1 blue k27ac only 2 green NONE 3 light green k4me1 only 4 yellow BOTH
1
2
3
4
k4me1 WT
80
k4me1 WT
1
k27ac WT
80
k27ac WT
1
Sox2_singles_bw
46
Sox2_singles_bw
4
Sox2_spheres_bw
23
Sox2_spheres_bw
4
Enhancer Visel
Enhancer Visel
Sox2_Singles_Q5_aggregated_peaks
ks.xls_peak_17109
Sox2_Spheres_Q5_aggregated_peaks
aks.xls_peak_7345
Lodato SOX2 - Diff - TetO - Brn2
Lodato SOX2 Diff - rtta - dox
Lodato SOX2 ESC
Lodato SOX2 NPC
Sox2
STS Markers on Genetic and Radiation Hybrid Maps
STS Markers
RefSeq Genes
RefSeq Genes
Non-Mouse RefSeq Genes
Other RefSeq
Ensembl Gene Predictions - archive 65 - may2012
Human Proteins Mapped by Chained tBLASTn
Publications: Sequences in Scientific Articles
Sequences
Mouse mRNAs from GenBank
Mouse ESTs That Have Been Spliced
Spliced ESTs
Placental Mammal Basewise Conservation by PhyloP
2.1
Mammal Cons 0
-3.3
Multiz Alignments of 30 Vertebrates
Rat
Human
Orangutan
Dog
Horse
Opossum
Chicken
Stickleback
Simple Nucleotide Polymorphisms (dbSNP build 128)
SNPs (128)
Repeating Elements by RepeatMasker
RepeatMasker
Human (Feb. 2009 (GRCh37/hg19)) Alignment net
Level 1
Level 2
Level 3
Level 4
Level 5
Level 6
Human (Feb. 2009 (GRCh37/hg19)) Chained Alignments
chr21 + 15515k
Chromosome Color Key:
1 2 3 4 5 6 7 8 9 10 11 12 13 14 15 16 17 18 19 20 21 22 X Y M Un

### Figure S3

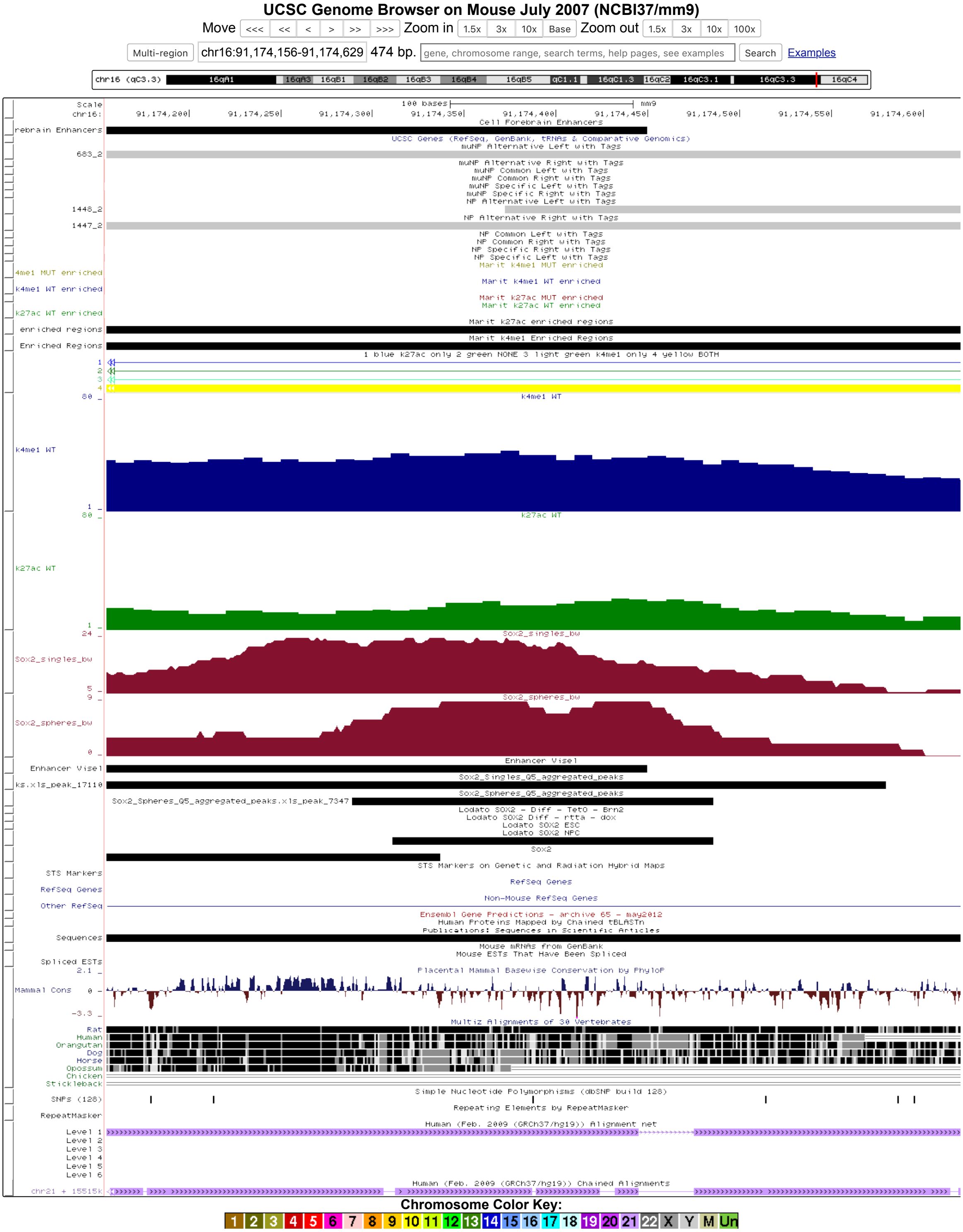

UCSC Genome Browser on Mouse July 2007 (NCBI37/mm9)
Move <<< << < > >> >>> Zoom in 1.5x 3x 10x Base Zoom out 1.5x 3x 10x 100x
Multi-region chr16:91,174,156-91,174,629 474 bp. gene, chromosome range, search terms, help pages, see examples Search Examples
chr16 (qC3.3) 16qA1 16qA3 16qB1 16qB2 16qB3 16qB4 16qB5 qC1.1 16qC1.3 16qC2 16qC3.1 16qC3.3 16qC4
Scale 100 bases mm9
chr16: 91,174,200 91,174,250 91,174,300 91,174,350 91,174,400 91,174,450 91,174,500 91,174,550 91,174,600
Cell Forebrain Enhancers
rebrain Enhancers
UCSC Genes (RefSeq, GenBank, tRNAs & Comparative Genomics)
muNP Alternative Left with Tags
683_2
muNP Alternative Right with Tags
muNP Common Left with Tags
muNP Common Right with Tags
muNP Specific Left with Tags
muNP Specific Right with Tags
NP Alternative Left with Tags
1448_2
NP Alternative Right with Tags
1447_2
NP Common Left with Tags
NP Common Right with Tags
NP Specific Right with Tags
NP Specific Left with Tags
Marit k4me1 MUT enriched
4me1 MUT enriched
Marit k4me1 WT enriched
k4me1 WT enriched
Marit k27ac MUT enriched
Marit k27ac WT enriched
k27ac WT enriched
Marit k27ac enriched regions
enriched regions
Marit k4me1 Enriched Regions
Enriched Regions
1 blue k27ac only 2 green NONE 3 light green k4me1 only 4 yellow BOTH
1
2
3
4
k4me1 WT
80
k4me1 WT
1
k27ac WT
80
k27ac WT
1
Sox2_singles_bw
24
Sox2_singles_bw
5
Sox2_spheres_bw
9
Sox2_spheres_bw
0
Enhancer Vise1
Enhancer Vise1
Sox2_Singles_Q5_aggregated_peaks
ks.xls_peak_17110
Sox2_Spheres_Q5_aggregated_peaks
Sox2_Spheres_Q5_aggregated_peaks.xls_peak_7347
Lodato SOX2 - Diff - TetO - Brn2
Lodato SOX2 Diff - rtta - dox
Lodato SOX2 ESC
Lodato SOX2 NPC
Sox2
STS Markers on Genetic and Radiation Hybrid Maps
STS Markers
RefSeq Genes
RefSeq Genes
Non-Mouse RefSeq Genes
Other RefSeq
Ensembl Gene Predictions - archive 65 - may2012
Human Proteins Mapped by Chained tBLASTn
Publications: Sequences in Scientific Articles
Sequences
Mouse mRNAs from GenBank
Mouse ESTs That Have Been Spliced
Spliced ESTs
Placental Mammal Basewise Conservation by PhyloP
2.1
Mammal Cons 0
-3.3
Multiz Alignments of 30 Vertebrates
Rat
Human
Orangutan
Dog
Horse
Opossum
Chicken
Stickleback
Simple Nucleotide Polymorphisms (dbSNP build 128)
SNPs (128)
Repeating Elements by RepeatMasker
RepeatMasker
Human (Feb. 2009 (GRCh37/hg19)) Alignment net
Level 1
Level 2
Level 3
Level 4
Level 5
Level 6
Human (Feb. 2009 (GRCh37/hg19)) Chained Alignments
chr21 + 15515k
Chromosome Color Key:
1 2 3 4 5 6 7 8 9 10 11 12 13 14 15 16 17 18 19 20 21 22 X Y M Un

### Figure S1–S3. UCSC Genome Browser views of the three candidate enhancer regions (E1–3)

The UCSC Genome Browser (mouse genome assembly mm8, July 2007, NCBI37/mm9) was used to visualize the genomic coordinates and regulatory context of the three putative enhancer regions located within the *Sox2* locus. Each panel displays local gene organization, conservation, and chromatin features associated with the corresponding anchor region. RefSeq, Ensembl, and UCSC gene tracks illustrate the *Sox2* gene structure and neighboring annotated transcripts. Sequence conservation across vertebrates is represented as phastCons scores (blue). Chromatin accessibility and histone modification profiles (H3K4me1, H3K27ac) derived from ENCODE datasets are shown as enrichment peaks (red and purple), consistent with enhancer-associated chromatin states. Black bars denote DNase hypersensitive sites and regions annotated as candidate regulatory elements. Repetitive elements and STS markers are displayed in the lower tracks. The purple ruler indicates genomic position (100 bp scale). Coordinates for each region are: chr16:91,097,387–91,097,629 (E1), chr16:91,140,665-91,141,037 (E2), and chr16:91,174,156-91,174,629 (E3).

### Figure S4

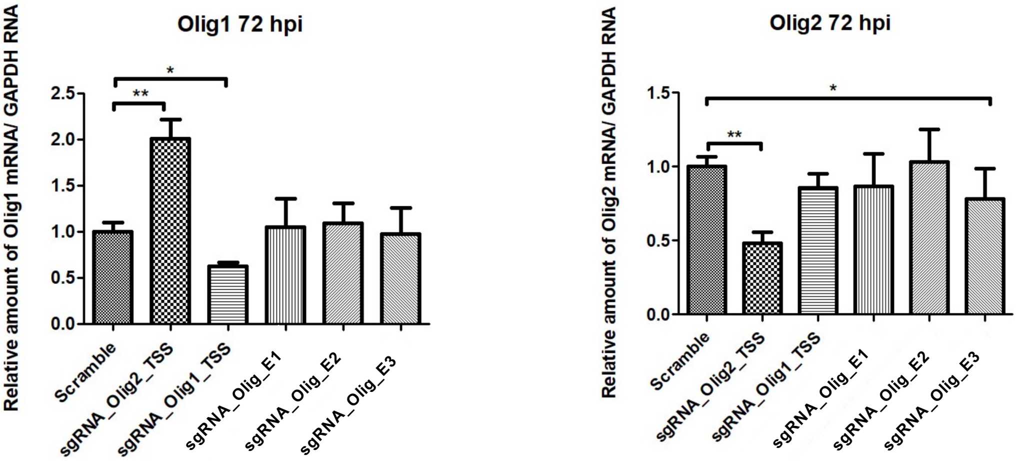



**Figure S4. qRT-PCR analysis of Olig1 and Olig2 after CRISPRi (72 hpi)**

Olig1 (left) and Olig2 (right) mRNA levels at 72 h post-infection in dCas9–KRAB-expressing cells transduced with the sgRNAs indicated on the x-axis. Expression is normalised to GAPDH and shown relative to the non-targeting scramble control (set to 1). Bars, mean of two independent experiments (each in technical triplicate); error bars, s.d. Significance: $P<0.02$ (*), $P<0.009$ (**), paired t-test.

### Figure S5

**A**

| | OLIG Mouse | OLIG Human |
|---|---|---|
| Eye | 0 | 1 |
| Eye+Brain | 49 | 9 |
| Brain | 3 | 22 |
| Other regions | 19 | 46 |
| Only RFP | 5 | 5 |
| Total embryos | 76 | 83 |

| | OLIG Mouse | OLIG Human |
|---|---|---|
| Eye % | 0 | 1 |
| Eye+Brain % | 64 | 11 |
| Brain % | 4 | 27 |
| Other regions | 25 | 55 |
| Only RFP | 7 | 6 |
| Total % | 100 | 100 |

**B**

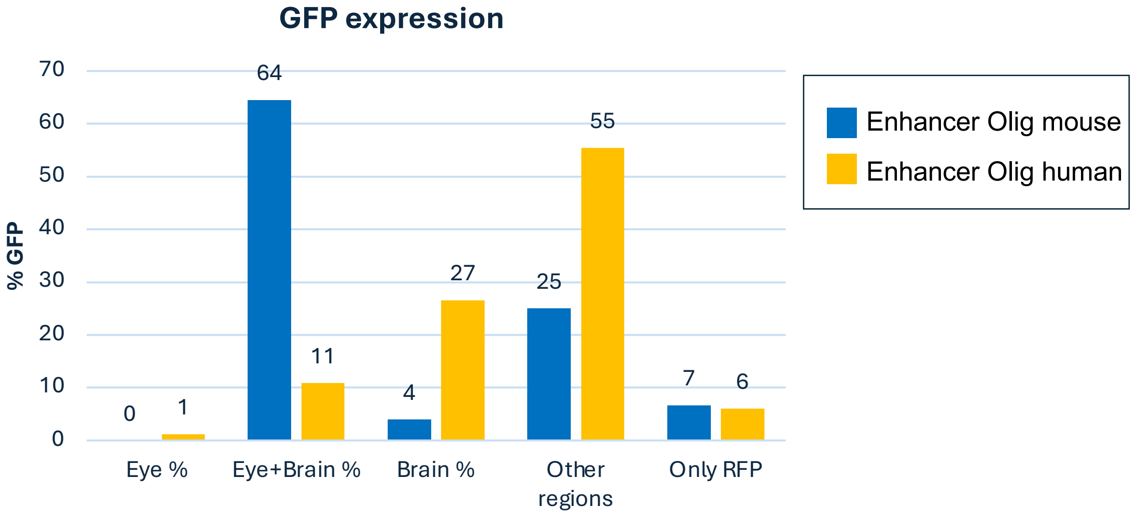


**C**

| | OLIG Mouse | OLIG Human |
|---|---|---|
| Head Expression | 52 | 32 |
| Other regions | 19 | 46 |
| Only RFP | 5 | 5 |
| Total embryos | 76 | 83 |

| | OLIG Mouse | OLIG Human |
|---|---|---|
| Head Expression | 68 | 39 |
| Other regions | 25 | 55 |
| Only RFP | 7 | 6 |
| Total % | 100 | 100 |

**D**

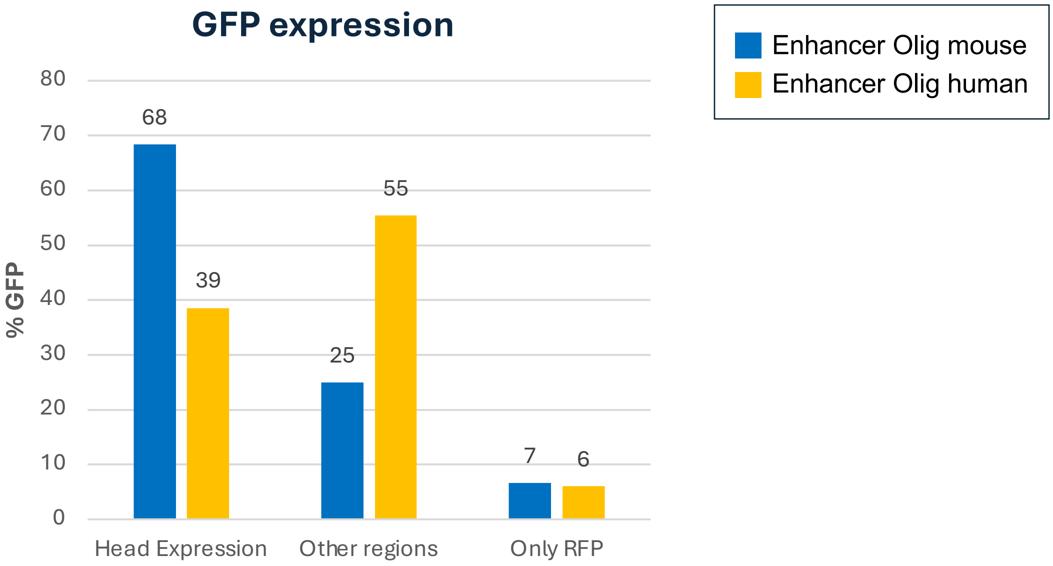

**Figure S5. Conserved enhancer activity of Olig E2 in zebrafish embryos**

Transient ZED reporter assays testing the mouse Olig E2 sequence used in CRISPRi and the conserved human orthologue. Both constructs drove EGFP in head/brain territories. Scored embryos: mouse, eye+brain 49/76 (64.5%), brain-only 3/76 (3.9%), RFP-only background 5/76 (6.6%); human, eye+brain 9/83 (10.8%), brain-only 22/83 (26.5%), RFP-only 5/83 (6.0%) **(A,B).** Activity outside the head was observed in a subset (mouse 19/76, 25.0%; human 46/83, 55.4%) **(C, D)**. ZED, zebrafish enhancer detection vector; RFP, transgenesis control.

### Figure S6

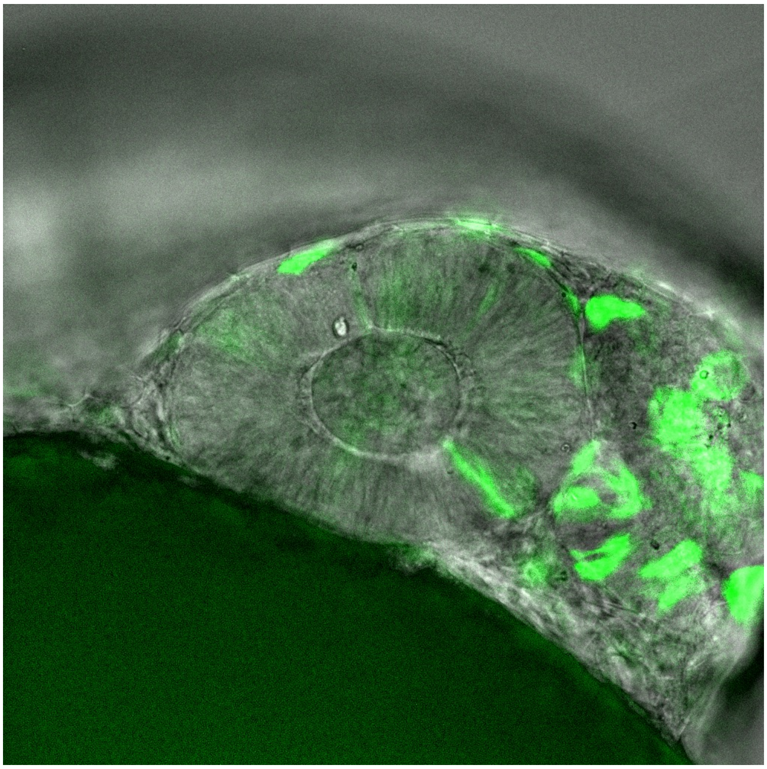

**Figure S6. Activity of the mouse Olig E2 element drives GFP expression in the developing zebrafish head.**

Fluorescence microscopy image of a 48 hpf *Danio rerio* embryo injected with a ZED vector containing the Olig mouse E2 element. Expression of GFP is detected as green fluorescence in the ocular region and head, reflecting the activity of the Olig E2 enhancer during early neurodevelopment.
